# Transplantation of a synaptogenic astrocyte subpopulation for reconnecting respiratory neural circuitry following spinal cord injury

**DOI:** 10.64898/2026.11.26.769131

**Authors:** Pauline Michel-Flutot, Angela Harbeck, Sharanya Suresh, Gabriela Daszewska-Smith, Samantha J. Thomas, David A. Jaffe, Kallon Crowther, Alexa Lauinger, Megan A. Lyttle, Shuxin Li, Angelo C. Lepore

## Abstract

We examined transplantation of a synaptogenic astrocyte subpopulation (Type C astrocyte) as an approach to reconnect damaged respiratory circuitry after chronic spinal cord injury (SCI). Transplantation of astrocyte lineage cells is a relatively unexplored – yet potentially powerful – strategy for SCI repair. Importantly, there is growing appreciation for astrocyte heterogeneity; however, in the context of transplantation, astrocytes have to date been approached as a homogeneous population. Therapeutic potential of astrocyte subtypes likely varies depending on disease mechanism, suggesting that subpopulation-specific astrocyte transplantation could potentially be used to selectively address specific pathophysiological targets. A majority of SCI cases occurs in cervical spinal cord, resulting in highly debilitating and persistent diaphragmatic respiratory dysfunction. To enhance synaptic connectivity of diaphragm motor circuitry after SCI, we performed intraspinal transplantation of Type C astrocytes targeted to the location of the phrenic motor neurons (PhMNs) that innervate diaphragm in a rat model of C2 lateral hemisection. Transplanted Type C astrocytes survived in injured spinal cord for long periods and maintained their astrocyte lineage. Type C astrocytes increased excitatory synaptic input onto PhMNs compared to transplantation of other astrocyte subtypes. Furthermore, using retrograde trans-synaptic pseudorabies virus tracing, we found that Type C astrocytes significantly increased synaptic input to PhMNs from the highly important population of pre-phrenic interneurons, demonstrating enhanced respiratory circuit reconnection. Our study is the first to therapeutically utilize the specialized function of a defined astrocyte subpopulation via a transplantation strategy, an innovative approach for SCI repair that can potentially extend to other diseases.

**MAIN POINTS:**

- Type C astrocyte subpopulation could be effectively isolated for transplantation.
- Type C astrocyte transplants robustly survived in injured spinal cord.
- Type C transplants maintained their astrocyte lineage in injured spinal cord.
- Type C astrocytes increased excitatory synaptic input to phrenic motor neurons following cervical SCI.
- Type C astrocytes increased synaptic connectivity between pre-phenic interneurons and phrenic motor neurons after SCI.

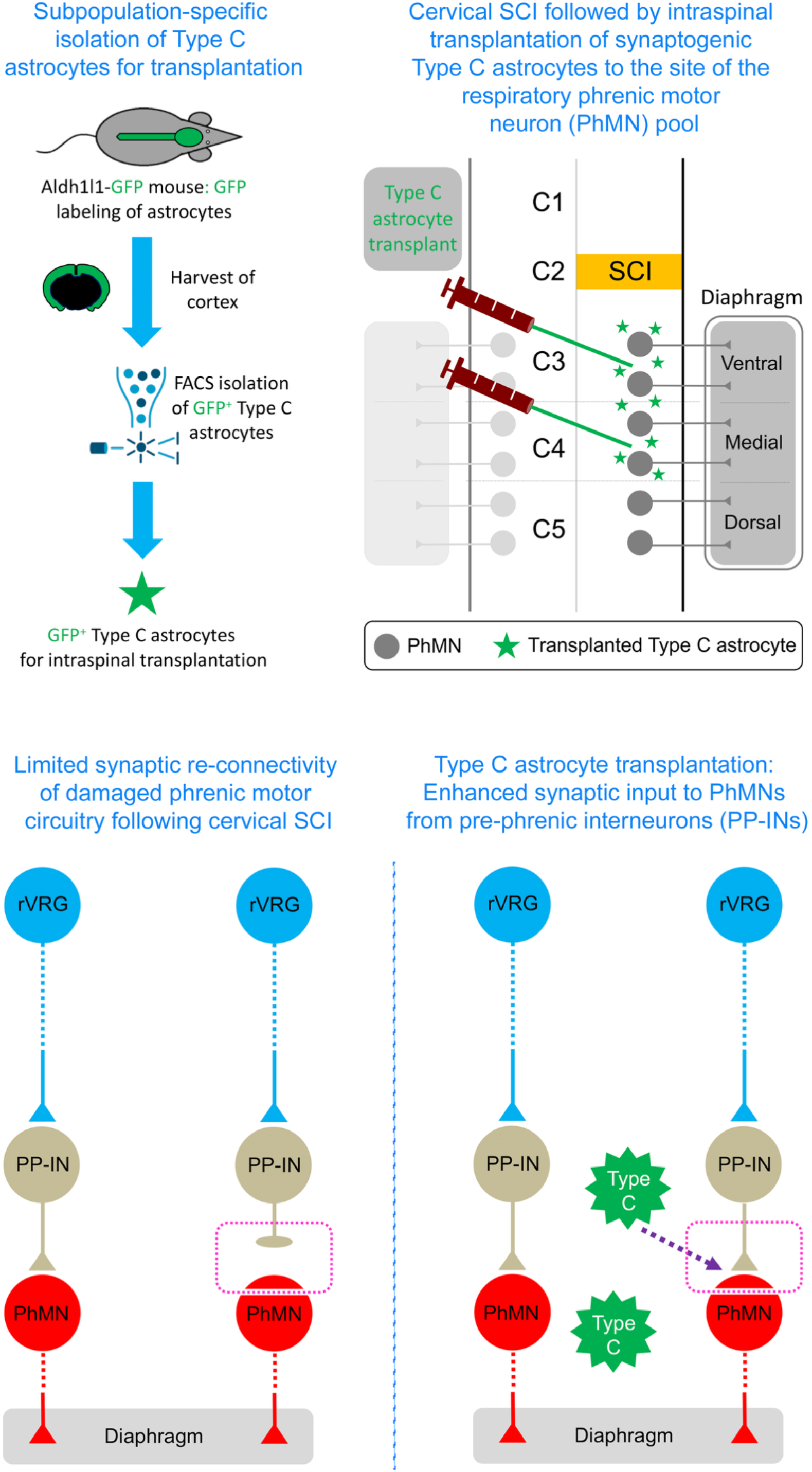
Graphical abstract.

## INTRODUCTION

Astrocytes perform a wide variety of functions in both the intact and injured central nervous system (CNS). Among their many roles, astrocytes promote synapse formation, maintain blood brain barrier properties, are an integral component of the tripartite synapse, and execute synaptomodulatory functions such as extracellular glutamate reuptake ^1^. Historically, astrocytes have been commonly viewed as a homogeneous cell population. More recently, however, there is growing appreciation for astrocyte heterogeneity based on CNS location, and even within the same CNS region or circuit ^2,3^. Whether there are specific astrocytes that perform distinct functions, and whether the therapeutic capacity of diverse astrocyte populations can be used for treating different neurological disorders, is beginning to be explored. As an example of differential therapeutic potential, recent studies have uncovered important roles for a select cortical astrocyte subpopulation in promoting synapse formation, as compared to both other astrocyte subpopulations within the cortex and also astrocytes from other CNS regions ^4^. While astrocyte heterogeneity is becoming increasingly recognized, differences in the intrinsic capacity of diverse astrocyte subpopulations are only beginning to be investigated for treating varying nervous system pathologies.

Transplantation has long been valued as a strategy for repair of CNS diseases such as spinal cord injury (SCI), mainly focusing on the therapeutic relevance of replacing lost neurons or oligodendrocytes. Little focus, however, has been dedicated to transplantation of astrocyte lineage cells. In context of SCI, astrocytes have not been a main transplantation focus due in part to the belief that reactive astrocytes inhibit axon growth ^5^. Recent studies, however, have demonstrated that reactive astrocytes are critical for preventing secondary expansion of tissue damage, and importantly that axon regrowth occurs through astroglial lesion borders ^6^. In addition, a number of studies have shown that transplantation of astrocyte lineage cells can be successfully used for SCI therapeutics. For example, astrocyte progenitor transplantation can promote both neuroprotection and regeneration of respiratory neural circuitry after SCI ^7–9^. However, to date, in the context of transplantation, astrocytes and astrocyte progenitors have largely been regarded as a homogeneous population of cells, not taking into account their important differences in therapeutically-relevant properties across astrocyte subpopulations. Therefore, it is critical to investigate whether various astrocyte subpopulations possess differential therapeutic properties when transplanted into the diseased nervous system. The therapeutic potential of discrete astrocyte subtypes is likely variable depending on the pathogenic mechanisms being investigated, suggesting that subpopulation-specific astrocyte transplantation may represent an innovative approach to selectively address specific pathophysiological targets.

Findings indicate that a subpopulation of adult-derived cortical astrocytes (i.e., Type C astrocytes) is enriched in genes associated with synaptogenesis and enhances synapse formation between co-cultured neurons compared with other astrocyte populations (e.g., Type A astrocytes) ^4^. Specifically, Type C astrocytes significantly enhance expression of presynaptic marker synapsin and postsynaptic marker PSD95 in co-cultured neurons ^4^. Furthermore, co-culturing neurons with Type C astrocytes revealed an increase in the frequency, but not amplitude, of postsynaptic excitatory and inhibitory currents, suggesting an increase in the number of functional synapses compared with both Type A astrocytes and bulk-isolated astrocytes ^4^. Recent work has also shown that the CD51^+^ astrocyte subpopulation (CD51 is the marker used to positively sort Type C astrocytes) is capable of performing this synaptogenic function *in vivo* ^10^. Furthermore, we reported that Type C astrocytes are largely absent from adult spinal cord in both intact and injured conditions ^11^, showing these astrocytes are not present endogenously in the context of SCI and suggesting that astrocyte-mediated synaptogenesis is likely limited. Therefore, as an innovative way of tailoring the therapeutic potential of discrete astrocyte populations to specific pathological conditions, we evaluated intraspinal transplantation of a distinct, putatively synaptogenic astrocyte subpopulation (Type C astrocytes) to enhance synaptic reconnection of respiratory neural circuit following cervical SCI.

A majority of SCI cases occur in the cervical region, resulting in persistent respiratory dysfunction that is associated with mortality, morbidities such as respiratory infections, and greatly reduced patient quality of life. Pulmonary compromise is a leading cause of mortality and morbidity after SCI, both acutely and at chronic stages ^12^. Limited spontaneous respiratory recovery can occur after SCI; however, this minimal response is often insufficient to regain significant breathing function or to perform other critical tasks such as coughing (which can result in respiratory infection) ^13^. Importantly, cervical SCI represents greater than half of all cases, in addition to often resulting in the most severe physical and psychological debilitation ^14^. Furthermore, there is decreased life expectancy for ventilator-dependent patients. There is therefore an urgent need for developing novel therapies for restoring respiratory function after cervical SCI.

Cervical trauma disrupts the critical neural circuitry that controls a number of respiratory muscles, in particular the diaphragm, a major muscle of inspiratory breathing ^15^. Phrenic motor neurons (PhMNs) located in ventral horn of the C3-C6 spinal cord directly innervate and regulate diaphragm muscle contraction ^16^. PhMN output is driven by descending pre-motor bulbospinal neurons residing in the medullary rostral ventral respiratory group (rVRG) ^17,18^. rVRG axon input to PhMNs involves a direct monosynaptic excitatory connection, as well as polysynaptic circuitry via pre-phrenic interneurons (PP-INs) of the cervical spial cord ^15^. After cervical SCI, partial-to-complete denervation of PhMNs from their supraspinal rVRG drive and from PP-IN input persistently compromises normal breathing and defensive cough mechanisms ^19^. However, axon regeneration, synaptic reconnection and consequent restoration of this critical pathway do not occur following SCI. It is therefore critical to identify and therapeutically enhance neuroanatomical and functional repair mechanisms relevant to this circuit.

Reconnection of respiratory neural circuitry after SCI represents an important therapeutic target that could benefit from interrogating the role of synaptogenic Type C astrocytes. After SCI, inhibitory mechanisms limit/prevent axon growth and ultimately the synaptic reconnectivity that will mediate functional restoration. These include: (1) neuronal-intrinsic factors (e.g., phosphatase and tensin homolog: PTEN) that limit the ability of both injured and spared CNS neurons to mount an axon growth response ^20^; and (2) environmental impediments such as an acellular cystic cavity, the physical and molecular barrier presented by the reactive scar, myelin-associated inhibitory molecules, and repulsive axon guidance molecules ^21^ ^22^. A large body of work in SCI models has demonstrated that, with therapeutic intervention, adult CNS axons can be stimulated under certain conditions to regrow. For example, we have shown that pharmacological modulation of the PTEN signaling pathway (which plays a central role in developmental downregulation of neuron-intrinsic axon growth capacity ^23–25^) using our blood brain barrier-permeable PTEN antagonist peptide (PAP) promotes regrowth of damaged rVRG axons after C2 lateral hemisection (C2Hx) SCI ^26^. However, despite this robust regeneration, we find relatively limited synaptic reinnervation of PhMNs by the extending fibers, in particular in the chronic paradigm of cervical SCI, leading to only a minimal recovery of diaphragm function.

To enhance synaptic connectivity between key neuron populations of the phrenic motor circuit after cervical SCI, in the present study we performed intraspinal transplantation of Type C astrocytes targeted to the location of the PhMN pool using the rat C2Hx model treated with PAP. We evaluated: the in vivo fate of these transplant-derived cells in the injured spinal cord; effects on excitatory synaptic innervation of PhMNs; synaptic connectivity of phrenic circuitry using trans-synaptic tracing; and diaphragm function using in vivo electromyography (EMG) recording. To our knowledge, this study is the first to exploit the specialized function of a specific astrocyte subpopulation using transplantation to promote reconnection of damaged circuitry in the context of SCI.

## MATERIALS AND METHODS

### Ethics statement

Female Sprague Dawley rats (Envigo, USA, n = 27, 230-250 g) were used for this study. All animal procedures were approved by the Thomas Jefferson University Institutional Animal Care and Use Committee (IACUC) and conducted in compliance with the National Institutes of Health (NIH) Guide for the Care and Use of Laboratory Animals and the ARRIVE (Animal Research: Reporting of In Vivo Experiments) guidelines. Animals were housed three animals per cage in a temperature, humidity, and light-controlled environment. Food and water were provided *ad libitum* on a 12-hour light/dark cycle. Only female animals were used in this study, as we optimized and comprehensively characterized the C2Hx model both functionally and histologically in female rats in our previous work ^27,28^. Animals were randomly assigned to experimental groups, and all surgical procedures and subsequent analyses were conducted in a blinded manner.

### C2 spinal cord lateral hemisection surgery

All animals received a C2Hx on the right side ^29^. Rats were anesthetized with isoflurane (Piramal Critical Care, USA; ∼1.5% in O_2_). Buprenorphine (endo, USA; 0.03 mg/kg), trimethoprim, sulfadoxine (Somerset, USA; 30 mg/kg), medetomidine (Placadine, USA; 0.1 mg/kg) and carprofen (Rimadyl, 5 mg/kg) were administered subcutaneously 10-20 min before inducing isoflurane anesthesia in a closed chamber (induction with 5% isoflurane in 100% O_2_). Rats were orotracheally intubated and ventilated with a rodent ventilator (model 683; Harvard Apparatus, South Natick, MA, USA). Anesthesia was maintained throughout the procedure (1.5–2% isoflurane in 100% O_2_). Skin and muscles were retracted, and a C2 laminectomy and durotomy were performed. Spinal cord was then hemisected unilaterally just caudal to the C2 dorsal roots with micro-scissors, followed with a micro-scalpel to ensure the section of all remaining fibers. Muscle and skin were then sutured. At the conclusion of the procedure, rats were injected with antisedan (1.2 mg/kg, s.q.) (Zoetis, Parsippany-Troy Hills, New Jersey) to reverse medetomidine, as well as with lactated Ringer’s solution (4 ml, s. q.). Isoflurane was discontinued, the endotracheal tube was removed, and the animal was monitored throughout recovery. All rats were treated with PAP (1 mg/day, s.c. injections, twice a day) for 5 weeks, starting the next day after surgery.

### Astrocyte isolation and transplantation

At nine weeks after C2Hx surgery, rats were transplanted with either medium-only (n = 9), bulk astrocytes (n = 9), or Type C astrocytes (n = 9). For astrocyte isolation, Aldh1l1-EGFP/Rpl10a JD130 mice (RRID:IMSR_JAX:030247) were perfused with 20 mL of 20 mM ethylenediaminetetraacetic acid (EDTA, BP2482-1, Thermo Fisher Scientific, Waltham, MA, USA) in 1X phosphate-buffered saline (PBS, BP399-1, Thermo Fisher Scientific), and the brain was dissected out. Brains were digested in papain (2.5mg/mL REF), L-cystein grains and DNase I in DMEM/F12 medium (1640, 21875-034, Thermo Fisher Scientific) in an incubator (5% CO_2_) for 20 min at 37°C. Samples were passed through a nylon mesh (70 µm pore size) in a 50 mL tube using a Medium Mix composed of RPMI (1640, 21875-034, Thermo Fisher Scientific), 5% FBS, as rinsing medium to obtain cell suspensions. Cells were washed for 10 min at 300xg at 4°C. The supernatant was eliminated, and the pellet was resuspended in 10 mL of 35% Percoll (GE-healthcare, 17-0891-01, in 1X PBS) per brain. Samples were centrifuged for 10 min at 700xg (acceleration = 9 and deceleration = 0) at 4°C. Pellets were washed in 1X PBS for 10 min at 300xg at 4°C. Cell suspension was transferred to a 96-well plate. Cells were centrifuged for 3 min at 1,300 rpm at 4°C. Cells were then incubated for 5 min at 4°C in 100 µL/well of a mix composed of Fixable Viability Dye eFluor™ 780 (1:2,000, 65-0865-18, Invitrogen, Waltham, MA, USA) in 1X PBS. 100 µL of 1X PBS were added in each well, and the plate was centrifuged for 3 min at 1300 rpm at 4°C. Cells were then incubated for 20 min at 4°C in 50 µL/well with a panel of antibodies conjugated to a fluorophore in an Antibody Mix (RPMI without phenol red + FBS 0.5% + DNase I (0.5mg/mL) + antibodies), and directed against the following markers: PE-CD51 (BioLegend, #104106; RRID:AB_2129493), APC-CD63 (BioLegend, #143906; RRID:AB_2565496), BV421-CD71 (BioLegend, #113813; RRID:AB_10899739). A small fraction of cells was labeled with corresponding isotypes to assess nonspecific staining and guide gate placement for the identification of cell population of interest (rBioLegend, #400408, #400512, and #400535). 150 µL of Transparent Medium Mix (RPMI w/o phenol + 10% FBS Stock + EDTA (2 mM) + 1% NEAA) were added to each well, and the plate was centrifuged for 3 min at 1,300 rpm at 4°C. Cells were resuspendend in a Transparent Medium Mix before sorting on a BD FACS ARIA II (BD Life Sciences, Franklin Lakes, NJ, USA) or Cytek AURORA. Analysis was performed using FlowJo™ v10.8.1 Software (BD Life Sciences, Franklin Lakes, NJ, USA). Sorted cells were collected in Glial Medium (RPMI GlutaMax + 20% Hi-FBS Stock + 2% NEAA). For the bulk astrocyte condition, all EGFP^+^ cells were sorted. For the Type C astrocyte group, EGFP^+^/CD51^+^/CD61^-^/CD71^-^ cells were sorted. Cells were centrifuged for 3 min at 1,300 rpm at 4°C, and pellet was resuspended at a concentration of 250,000 cells/0.5 µL of Glial Medium. Cells were transplanted (2 sites with 250,000 cells each per rat) with bulk astrocytes or Type C astrocytes (or with just 2x 0.5 µL of Glial Medim for the medium-only condition) in the C3 and C4 ventral horn ipsilateral to the C2Hx site ^9,30,31^. Rats were given cyclosporineonce daily (10mg/kg; Sandoz Pharmaceuticals, East Hanover, NJ) starting 5 days before transplantation and until euthanasia ^32,33^.

### Retrograde labeling of phrenic motor neurons (PhMNs)

Five days before euthanasia, rats were anesthetized with isoflurane (5% for induction; 2-2.5% for maintenance) and 15-20 μL of cholera Toxin B Subunit (CTB, #104 List Biological, Campbell, California, USA) was bilaterally injected into the intrapleural space to retrogradely label PhMNs, as previously described ^34^.

### Diaphragm electromyography (EMG) recordings

All animals were assessed for diaphragm motor activation ^26,35^. Three days before euthanasia, rats were anesthetized with isoflurane (5% for induction; 2-2.5% for maintenance, air balanced). Animals were placed on a heating pad to maintain a constant body temperature at 37.5 ± 0.5 °C. Depth of anesthesia was confirmed by the absence of response to toe pinch. A laparotomy was performed, and the liver was gently moved dorsally to access the diaphragm. Gauze soaked with warm PBS was placed on the liver to prevent dehydration. A handmade bipolar surface silver electrode was used to record spontaneous diaphragm EMG during poikilocapnic normoxic. EMGs were amplified (Model 1800; gain, 100; A-M Systems, Everett, WA, USA) and band pass-filtered (100 Hz to 10 kHz). The signals were digitized with an 8-channel PowerLab data acquisition device (Acquisition rate: 4 k/s; AD Instruments, Dunedin, New Zealand; RRID:SCR_018833) connected to a computer and analyzed using LabChart 8 Pro software (AD Instruments, Dunedin, New Zealand; RRID:SCR_017551). The bilateral diaphragmatic EMGs were integrated twice (50 ms constant decay).

### Trans-synaptic labeling of phrenic motor circuitry

Immediately after EMG recording (72 hours prior to euthanasia), anesthesia was switched to 2-2.5% isoflurane in 100% O_2_ balanced. 3µL of PRV-614 (PRV-Bartha from the Princeton Neuroscience Institute Viral Core Facility, produced on 04/03/24) was injected selectively into the ventral portion of the ipsilesional hemi-diaphragm ^36^. Tissues were sutured and rats were given lactated Ringer’s solution (4 ml, s. q.) and buprenorphine (0.01 mg/kg, s.q.) (Patterson Veterinary, Greeley, Colorado).

### Tissue processing

Three days after PRV injection, animals were transcardially perfused with heparinized saline (0.9% NaCl), followed by 4% paraformaldehyde. Brain, brainstem and spinal cord were dissected out and postfixed at 4°C for 24h in 4% paraformaldehyde. Tissues were then cryoprotected for 48 h in 30% sucrose (in 1X PBS).

### Histological confirmation of lesion extent

The C1-C3 spinal cord was sectioned at 30 µm thickness with a cryostat (NX70, Thermo Fisher Scientific, Waltham, MA, USA), mounted on slides, and the injury was assessed with cresyl violet staining: 10 min in cresyl violet solution (0.001% cresyl violet acetate (C5042-10G, Sigma-Aldrich) and 0.125% glacial acetic acid (A/0400/PB15, Fisher Scientific) in distilled water); 1 min in 70% ethanol; 1 min in 95% ethanol; 2 × 1 min in 100% ethanol (E/0600DF/17, Fisher Scientific); 2 min in xylene (X/0100/PB17, Fischer Scientific); and cover-slipped with Eukitt^®^ mounting medium. Brightfield microscopy (Aperio AT2, Leica, Nanterre, France) was used to reconstruct the extent of the lesion. Each injury was reported on a stereotaxic C2 metameric transverse plane, as described previously ^37^. Each reconstructed injury was digitized and analyzed with ImageJ 1.53n software (National Institutes of Health, Bethesda, MD, USA; RRID:SCR_003070). The area of lesioned tissue was measured and expressed as a percentage of the entire ipsilateral hemicord. No difference in lesion size was observed amongst the three experimental groups (medium-only: 96.7 ± 1.7%; bulk; 95.2 ± 1.5%; Type C: 95.0 ± 1.9%; one-way ANOVA: p = 0.6; p > 0.5 for all Tukey’s multiple comparisons), demonstrating lesion completeness and consistency across all animals.

### Immunohistochemistry

C3-C6 spinal cord free-floating sections (30 µm) were cut using a Microm HM550 cryostat (Thermo Fisher Scientific, Waltham, MA, USA). Free-floating sections were then stored at –20°C in cryoprotectant solution (30% sucrose, 30% ethylene glycol and 1% PVP40 in 1X PBS). Spinal cord sections were rinsed (3 x 5 min) in 1X PBS, then blocked for 30 min in blocking solution (5% normal donkey serum (NDS) and 0.2% triton in 1X PBS). Sections were then incubated overnight at 4°C in primary antibody solution (5% NDS and 0.1% triton in 1X PBS). The primary antibies used were rabbit anti-vGluT2 (1:500, #135-403, Synaptic Systems, Germany; RRID:AB_887883), goat anti-CTB (1:1,000, #703, List Biological, California, USA; RRID:AB_10013220), chicken anti-GFP (1,1000, Aves Labs, #GFP-1020; RRID:AB_10000240) to enhance visualization of GFP-labeled astrocytes, rabbit anti-GFAP (1,000, Millipore #AB5804, RRID:AB_2109645), and rabbit anti-dsRed (1:500, #632496, Living Colors DsRed pAb, Takara Bio, Mountain View, CA, USA; RRID: AB_10013483) to enhance PRV labeling visualization. Sections were washed 3 x 5 min in 1X PBS and then incubated in secondary antibody solution (5% NDS and 0.1% triton in 1X PBS) for 2h at RT. The following corresponding secondary antibodies were used: donkey anti-chicken Alexa Fluor 488 (1:2,000, A78948 Invitrogen, Carlsbad, CA, USA; RRID:AB_2921070), donkey anti-rabbit Alexa Fluor 594 (1:2,000, A21207 Invitrogen; RRID:AB_141637), donkey anti-goat Alexa Fluor 594 (1:2,000, A11058 Invitrogen; RRID:AB_2534105), and donkey anti-rabbit Alexa Fluor 647 (1:2,000, A31573 Invitrogen; RRID:AB_2536183). Sections were then washed 3 x 5 min in 1X PBS, mounted on slides, and coverslipped using mounting medium. PP-INs were counted using a Leica epifluorescence scope (Axio Imager M2), and representative images were captured with a Leica SP8 confocal microscope (Leica Microsystems Inc., Buffalo Grove, IL, USA) and LAS X imaging software (RRID: SCR_013673).

### Data processing and statistical analyses

For EMG analysis, the amplitude of at least ten double-integrated diaphragm EMG inspiratory bursts during normoxia was calculated from the injured side with LabChart 8 Pro software (AD Instruments). Fiji (RRID:SCR_002285) was used for all image analyses ^38^. One-way ANOVA or Kuskal-Wallis test were performed for analysis of EMG, vGluT2, and PRV data. Welch’s t-test was used for comparing percentage of GFP-positive transplant-derived cells expressing GFAP between bulk and Type C groups. All data were presented as mean ± SE. Statistical analyses were considered significant when p < 0.05. GraphPad Prism 11.1.0 (224) software (Boston, Massachusetts USA; RRID:SCR_002798) was used for all analyses.

### Data availability

All raw data from this study will be deposited to the Open Data Commons for Spinal Cord Injury (ODC-SCI) for open sharing of data according to the FAIR data principles.

## RESULTS

### Isolation of Type C astrocytes and bulk unsorted astrocytes using FAC sorting

To isolate select astrocyte subpopulations for transplantation, we used the aldehyde dehydrogenase 1 family member L1 (Aldh1l1) GFP reporter mouse ^11^, which fluorescently labels all astrocytes across the CNS. GFP-labeled astrocytes from cortex of one month old Aldh1l1-GFP mice were first isolated by fluorescence activated cell sorting (FACS) and then further sorted based on differential combinatorial expression of a panel of cell surface markers (i.e., CD51, CD71, CD63), as previously described ^4^ (Figure 1A). Type C astrocytes from cortex were harvested based on expression of CD51 but lack of CD63 or CD71 (Figure 1B-G), while other astrocyte subpopulations (Type A, B, D, E) can be identified by other single or combinatorial expression patterns of CD51, CD71 and CD63. We also obtained bulk unseparated astrocytes from cortex by isolating all Aldh1l1-GFP^+^ astrocytes without consideration of CD51, CD71 or CD63 expression.

**Figure 1:**
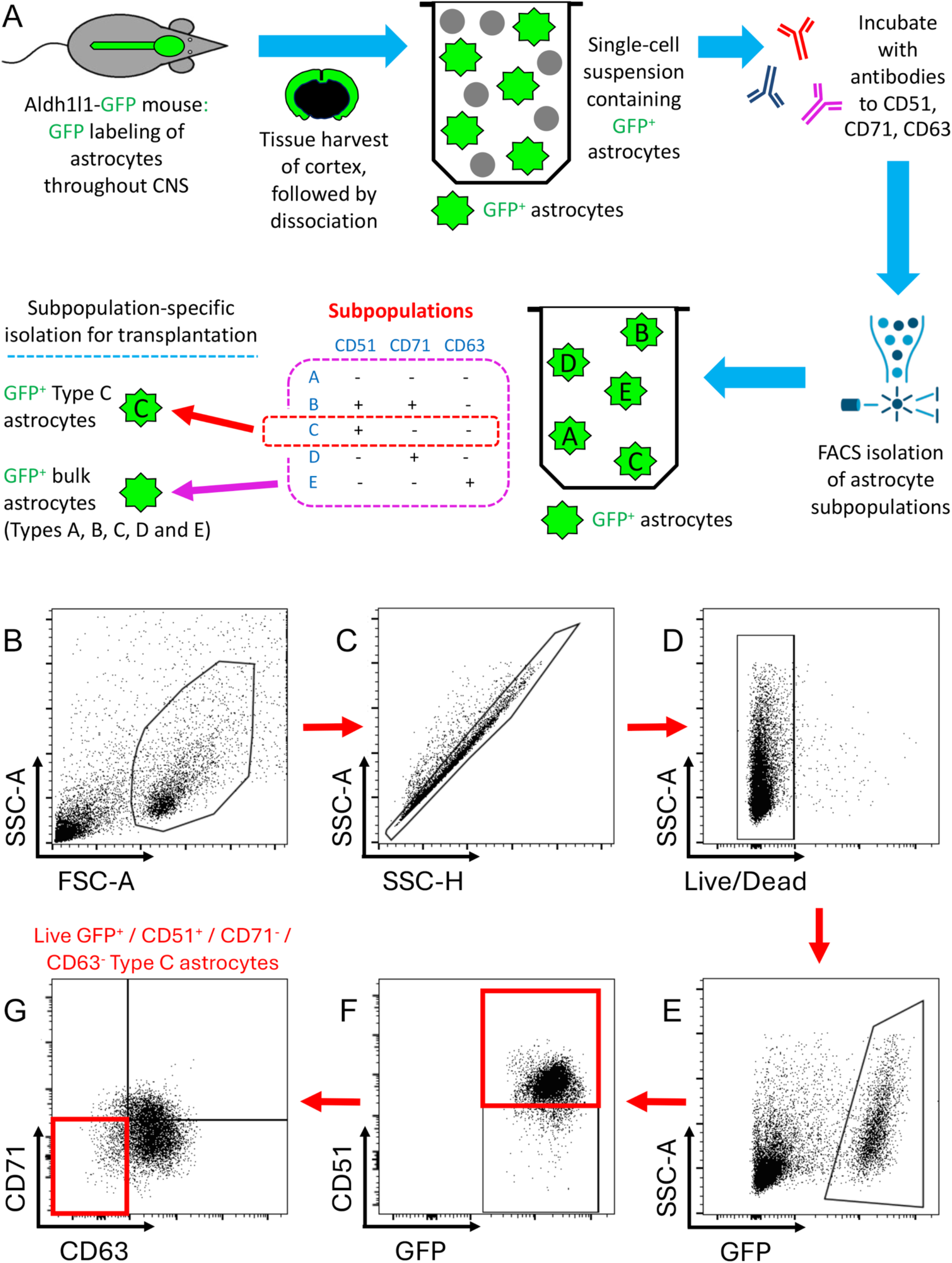
FACS-based isolation of Type C astrocytes and bulk unsorted astrocytes. To isolate select astrocyte subpopulations, cortex from one month old *Aldh1l1*-GFP reporter mice was dissected, followed by dissociation to a single-cell suspension (**A**). Cells were incubated with antibodies against CD51, CD71, and CD63. GFP-labeled astrocytes were isolated by fluorescence activated cell sorting (FACS) and then further sorted into specific subpopulations based on differential combinatorial expression of three cell surface markers. Type C astrocytes were harvested based on expression of CD51, but lack of CD63 or CD71. Bulk unseparated astrocytes were obtained by isolating all Aldh1l1-GFP^+^ astrocytes without consideration of CD51, CD71 or CD63 expression. Representative FACS plots show selection for intact cells (**B**), singlet cells (**C**), live cells (**D**), GFP-positive cells (**E**), CD51-positive astrocytes (**F**), and CD63-negative CD71-negative astrocytes (**G**).

### Intraspinal transplantation paradigm

We used the rat C2Hx ^39^, a powerful SCI model employed extensively to investigate respiratory dysfunction ^40^ that provides the advantage of completely interrupting descending pathways on the injury side ^41^. Furthermore, our previous work in this model demonstrated that PAP administration promotes extensive regrowth of axon populations of phrenic motor circuitry, but only limited synaptic reconnectivity of these axons with PhMNs ^26,42^. In the current study, starting at one day after C2Hx, we subcutaneously administered PAP to all rats twice-daily until animal sacrifice ^26^. At week-10 post-injury, we then transplanted Type C astrocytes or bulk unseparated astrocytes (or performed similar intraspinal microinjection of medium only as an additional control) directly into the ipsilesional PhMN pool ^43^, just caudal to the C2Hx at two locations (ventral horn of C3 and C4) (Figure 2A-B). We selected this experimental design to allow sufficient time for PAP-induced axon growth to occur prior to transplantation, and then for transplant-mediated modulation of synaptic connectivity to follow. In addition, we choose to selectively target transplantation to the C3-C4 portion of the phrenic nucleus; while the PhMN pool extends as a continuous column across C3 to C6 ventral horn, more caudally located PhMNs preferentially innervate the dorsal subregion of diaphragm muscle, while more rostrally located PhMNs (i.e., those targeted by our transplantation paradigm) differentially innervate ventral diaphragm^44^. We transplanted mouse-derived cells into cyclosporin A (CSA) immunosuppressed rat host since our cervical SCI model, circuit labeling strategies, and in vivo functional analyses are all optimized in rat ^9,26,45,46^. Although CSA is mildly neuroprotective after SCI ^47^, we controlled for this, as rats in all groups received CSA. At week-15 post-injury, we then delivered the non-trans-synaptic retrograde tracer, cholera toxin subunit B (CTB), via intrapleural injection to selectively label PhMN cell bodies (Figure 3A) ^26^. Additionally, at week-16 (three days prior to sacrifice), we injected the retrograde trans-synaptic tracer, pseudorabies virus (PRV-614: red fluorescent protein reporter expressed in PRV-infected neurons), directly into the ventral portion of the ipsilesional hemi-diaphragm muscle to selectively label PP-INs synaptically connected to PhMNs positioned in the rostral portion of the phrenic nucleus (Figure 4A) ^36^.

**Figure 2:**
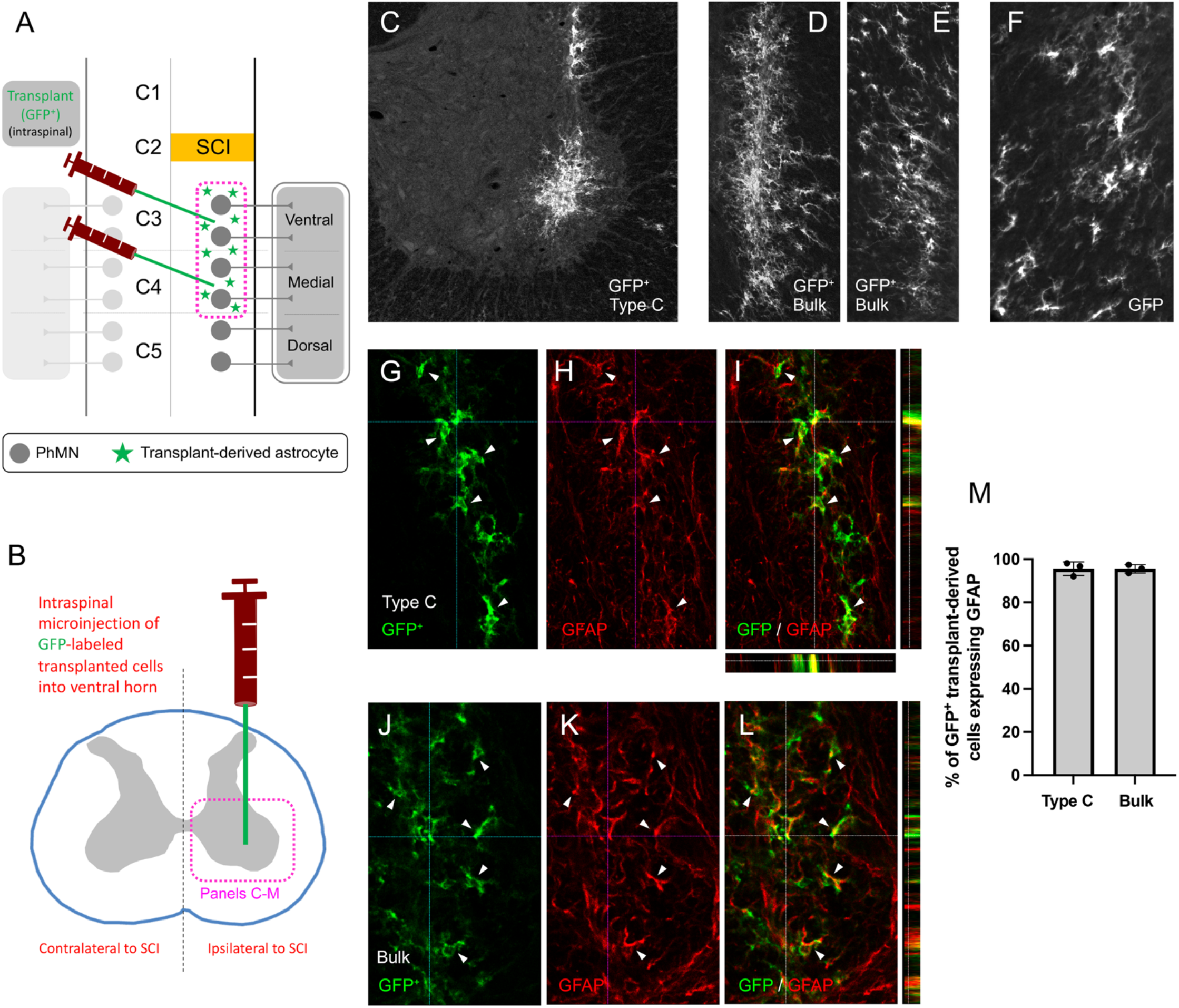
In vivo fate of Type C and bulk unsorted astrocyte transplants in injured spinal cord. Transplantation paradigm: GFP-labeled Type C or bulk unsorted astrocytes were transplanted into ipsilesional C3 and C4 ventral horn to anatomically target location of the portion of the PhMN pool that innervates ventral hemi-diaphragm (**A**-**B**). Survival of both GFP-labeled Type C (**C**) and bulk unsorted (**D**-**E**) astrocytes in the ipsilesional C3-C4 ventral horn at 6 weeks post-injection in C2Hx rats. GFP^+^ cells were consistently observed in each transplanted animal over a large rostral-caudal distance; example of this rostral-caudal distribution of transplant-derived cells over multiple sections is shown in D-E. GFP^+^ transplant-derived cells exhibited astrocyte morphologies (**F**). Nearly all GFP^+^ cells in both Type C (**G**-**I**) and bulk (**J**-**L**) conditions co-expressed the astrocyte marker, glial fibrillary acid (GFAP). Arrowheads denote some examples of GFP^+^/GFAP^+^ double-labeled cells. Quantification of the percentage of GFP^+^ cells that co-labeled with GFAP at week-16 following injury (**M**). Type C: 95.57 ± 1.82% of GFP^+^ cells expressing GFAP; bulk: 95.50 ± 1.13; p = 0.98; Welch’s t-test.

**Figure 3:**
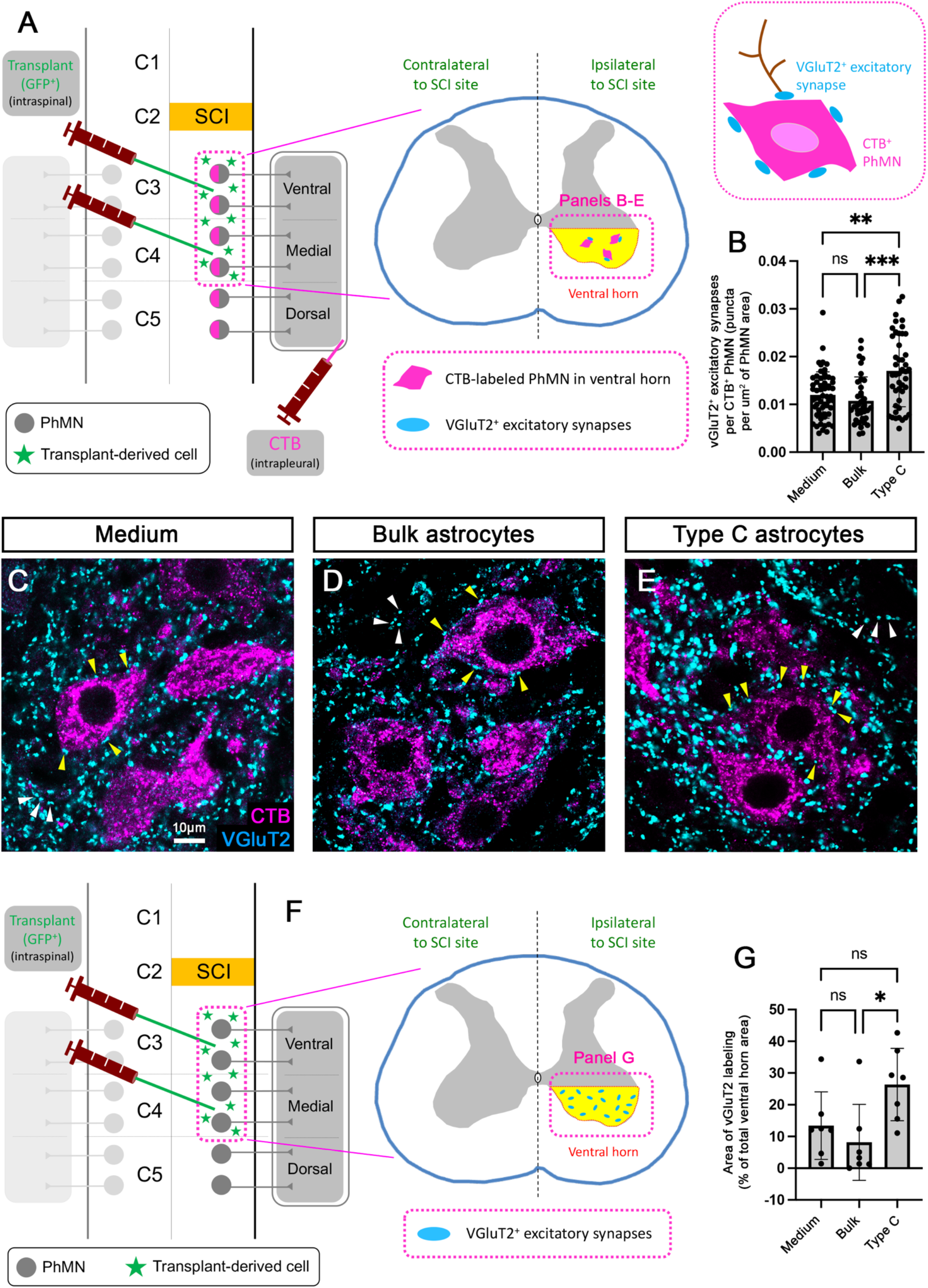
Type C astrocytes increased numbers of putative excitatory synapses on PhMNs following transplantation into injured spinal cord. (**A**) Schematic showing location of imaging and quantification in panels B-E. Representative single z-section confocal images of immunohistochemistry for CTB^+^ PhMNs and the excitatory presynaptic marker vesicular glutamate transporter 2 (vGlut2) in the ipsilesional ventral horn at C3-C4 (**C**-**E**). Yellow arrowheads in panels C-E denote some examples of VGluT2^+^ excitatory synapses on the cell body of CTB^+^ PhMNs. White arrowheads in panels C-E denote some examples of VGluT2^+^ excitatory synapses in the surrounding ventral horn that are not on a CTB^+^ PhMN. Compared to C2Hx rats that received medium only or bulk astrocytes, Type C astrocyte transplantation increased number of VGluT2^+^ putative excitatory synaptic connections per CTB^+^ PhMN in the ipsilesional C3-C4 ventral horn at week-16 post-injury (**B**). (**F**) Schematic showing location of quantification in panel G. Type C astrocytes increased total number of vGlut2^+^ excitatory synapses in the C3-C4 ventral horn at the location of transplantation when assessed at week-16 post-injury (**G**). VGluT2/CTB analysis in panel B: medium: 0.012 ± 0.00064 puncta per µm^2^ of PhMN area; bulk: 0.011 ± 0.00081; Type C: 0.017 ± 0.0011; medium vs. bulk: p = 0.62; medium vs. Type C: * p = 0.0038; bulk vs. Type C: * p = 0.0001; Kruskal-Wallis. VGluT2 analysis in panel G: medium: 13.44 ± 4.021% of ventral horn area; bulk: 8.15 ± 4.52; Type C: 26.36 ± 4.31; medium vs. bulk: p = 0.66; medium vs. Type C: p = 0.11; bulk vs. Type C: * p = 0.02; one-way ANOVA.

**Figure 4:**
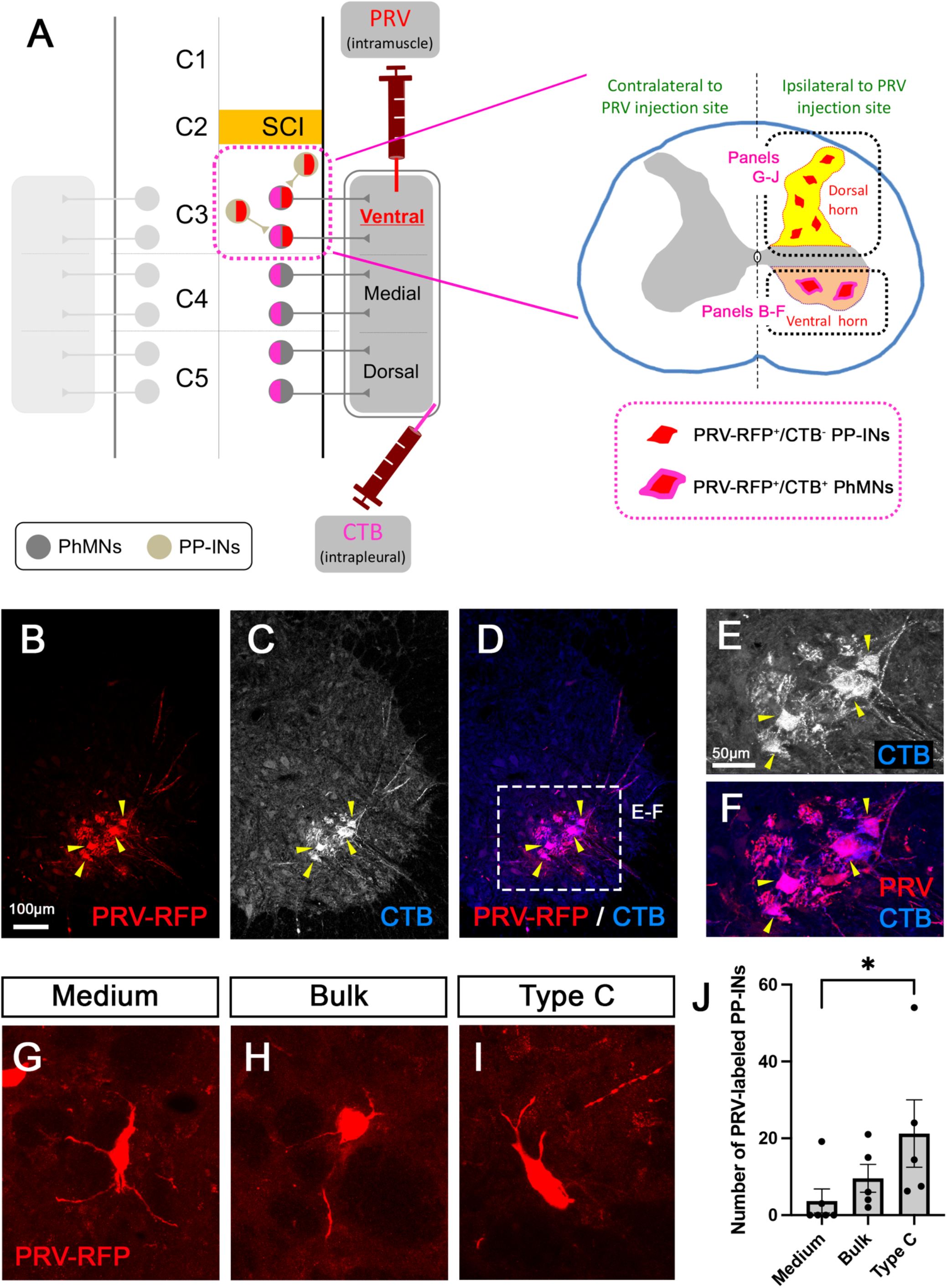
Type C astrocytes enhanced synaptic connectivity between PP-INs and PhMNs following transplantation into injured spinal cord. (**A**) Retrograde trans-synaptic tracer, pseudorabies virus (PRV), was injected selectively into ventral region of ipsilesional diaphragm, resulting in infection/labeling of C3-C4 PhMNs and any PP-INs monosynaptically connected to these PhMNs. Rat also received intrapleural injection of non-trans-synaptic retrograde tracer, cholera toxin B subunit B (CTB), which labeled only PhMNs. Schematic shows location of imaging and quantification in panels **B**-**J**. Rats were injected with PRV-RFP selectively into ventral portion of ipsilesional hemi-diaphragm, and PRV-RFP^+^ intrasegmental projecting PP-INs were analyzed in ipsilesional C3-C4 dorsal horn. There was significant co-labeling of PRV and CTB in C3-C4 ventral horn (**B-F**), demonstrating that PhMNs were efficiently infected with PRV, allowing for subsequent trans-synaptic transfer to pre-synaptic PP-INs. PRV-infected PP-INs labeled with RFP reporter in C3 dorsal horn ipsilateral to PRV injection site: medium only (**G**); bulk unsorted astrocytes (**H**); Type C astrocytes (**I**). Type C astrocyte transplantation significantly increased number of PRV-RFP^+^ PP-INs synaptically connected to PhMNs in ipsilesional C3 dorsal horn when assessed at week-16 post-injury (**J**). Medium: 3.70 ± 3.14 PRV^+^ PP-INs; bulk: 9.6 ± 3.61; Type C: 21.24 ± 8.77; medium vs. bulk: p = 0.38; medium vs. Type C: * p = 0.03; bulk vs. Type C: p = 0.95; Kruskal-Wallis.

### Type C astrocytes survived long term and maintained their lineage after intraspinal transplantation

We examined the *in vivo* fate of transplanted FACS-isolated Type C astrocytes and bulk astrocytes in the injured cervical spinal cord. Due to the permanent and heritable labeling strategy, we tracked transplant-derived cells using the GFP reporter. Both Type C (Figure 3C) and bulk (Figure 4D-E) astrocytes survived in spinal cord for at least six weeks post-injection (the longest time tested), though even longer-term survival is expected given our previous studies with astrocyte lineage transplantation ^9,30,43^. The vast majority of GFP^+^ transplant-derived cells were located in gray matter near the injection location, demonstrating injected astrocytes exhibited limited migration after intraspinal transplantation. In addition, transplant-derived cells exhibited astrocyte morphologies (Figure 3F), and nearly all GFP^+^ transplant-derived cells in both the Type C (Figure 3G-I) and bulk (Figure 3J-L) conditions were astrocytes, as they co-expressed glial fibrillary acid (GFAP) (Figure 3M). We found no differences between the fate of Type C and bulk transplants, showing that there was not differential integration of the two astrocyte transplant types, an important finding since this could potentially influence the effects of these cells on synapses. In addition, we never observed any signs of tumor formation from transplant-derived cells in cervical spinal cord, though we did not perform this assessment at more distant CNS locations or outside the CNS. Collectively, these findings demonstrate that Type C astrocytes can be effectively isolated and also showed persistent survival, integration and maintenance of astrocyte lineage in vivo in the injured adult spinal cord following transplantation.

### Type C astrocytes increased numbers of putative excitatory synapses on PhMNs following transplantation into injured spinal cord

To determine the impact of Type C astrocyte transplantation on synapse numbers following cervical SCI, we performed immunohistochemistry to identify GFP^+^ transplant-derived cells, CTB^+^ PhMNs, and the excitatory presynaptic marker vesicular glutamate transporter 2 (vGluT2) ^26,48,49^, followed by single z-section confocal analysis. We first investigated the effects on synapses specifically on PhMNs (Figure 3A). Compared to C2Hx rats that received medium only or bulk astrocytes, Type C astrocyte transplantation increased the number of VGluT2^+^ putative excitatory synaptic connections per CTB^+^ PhMN when assessed at week-16 post-injury (Figure 3B-E). In addition, Type C astrocytes increased the total number of vGluT2^+^ excitatory synapses in the C3-C4 ventral horn at the location of transplantation (Figure 3F-G). These findings demonstrate that transplanted Type C astrocytes can significantly and differentially modulate excitatory synapse numbers on host PhMNs compared to other astrocyte subpopulations.

### Type C astrocytes enhanced synaptic connectivity between PP-INs and PhMNs following transplantation into injured spinal cord

Given that Type C astrocytes enhanced excitatory synapse numbers on PhMNs, we sought to determine whether they could also affect synaptic connectivity between important neuron cell types of phrenic motor circuitry. Via targeted intra-muscle microinjection, we unilaterally applied trans-synaptic PRV tracer selectively to ventral portion of the ipsilesional hemi-diaphragm of all injured rats to investigate impact on PP-IN connectivity ^36^. We quantified numbers of PRV-labeled intrasegmentally-projecting PP-INs located in ipsilesional C3 spinal cord (Figure 4A), and we focused analysis specifically on dorsal horn given that our previous work showed that the largest number of PP-INs reside at this gray matter location ^36^. As shown in transverse sections, there was significant co-labeling of PRV and CTB in C3 ventral horn (Figure 4B-F), demonstrating that PhMNs were efficiently infected with PRV, allowing for subsequent trans-synaptic transfer to pre-synaptic PP-INs. Compared to control, Type C astrocyte transplantation significantly increased the number of PRV^+^ PP-INs at C3 synaptically connected to PhMNs when assessed at week-16 post-injury (Figure 4G-J). These findings demonstrate that Type C astrocytes were able to enhance synaptic connectivity of highly important PP-IN/PhMN circuitry following SCI, providing an innovative tool for circuit repair in SCI and potentially other nervous system diseases.

### Effects of Type C astrocyte transplantation on recovery of diaphragm motor activation after cervical SCI

We have previously shown that systemic administration of PAP alone induces limited recovery of diaphragm function in chronic C2Hx ^42^. We therefore investigated whether transplantation of Type C astrocytes can enhance PAP-induced functional recovery. Under normal eupnic breathing conditions, we evaluated inspiratory diaphragm motor activation by performing in vivo electromyography (EMG) recording from ipsilesional hemi-diaphragm (Figure 5A) ^46,50^. At week-16 post-injury, both Type C astrocyte and bulk astrocyte transplantation animals showed a strong trend toward higher amplitude of inspiratory EMG bursting compared to medium only control (Figure 5B-E). Specifically, this effect was observed in EMG recording from the ventral region of muscle, which is preferentially innervated by PhMNs located at the sites of transplantation.

**Figure 5:**
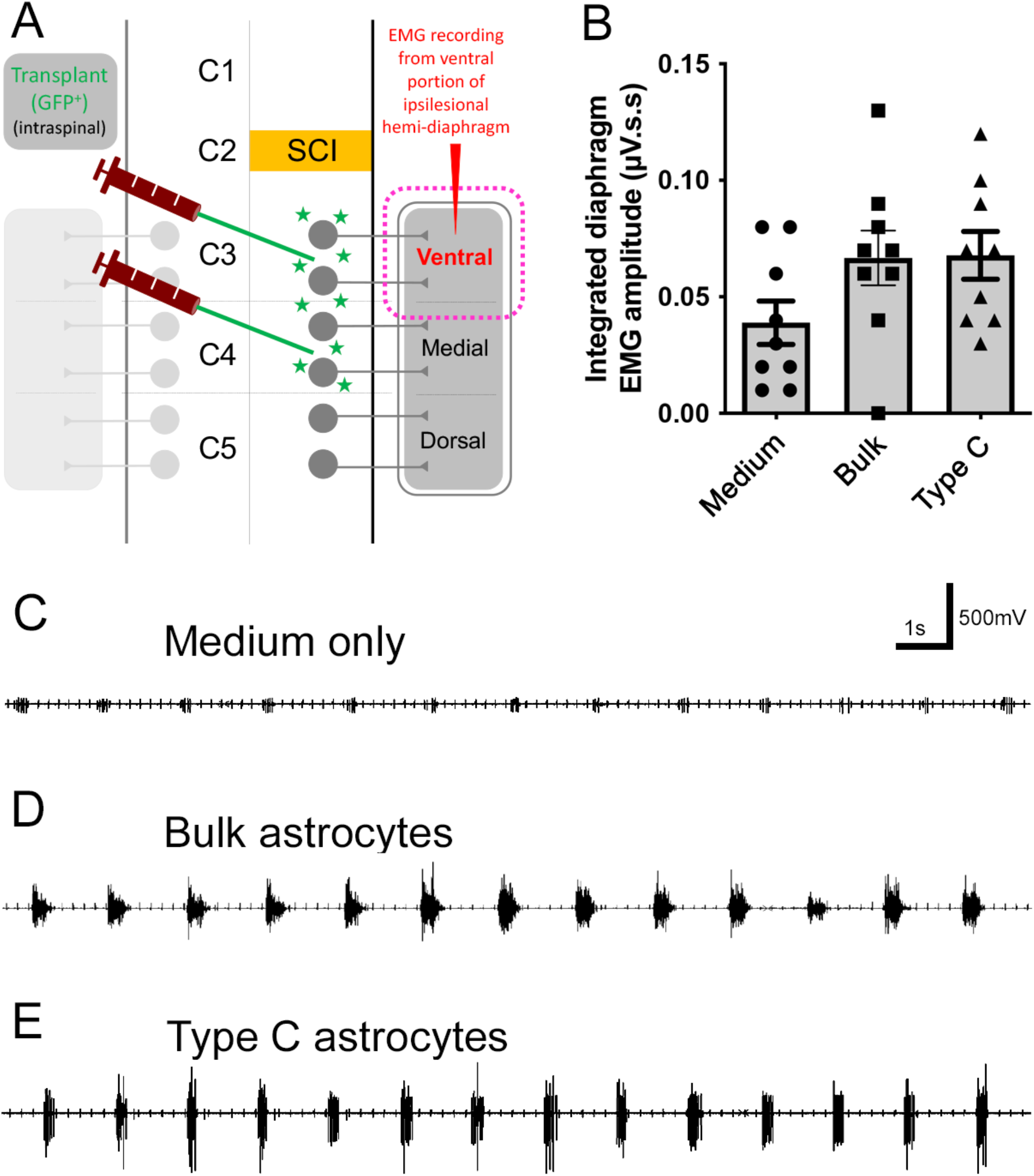
EMG assessment of diaphragm motor activation. (**A**) Schematic showing location of representative EMG traces and quantification in panels **B**-**E**. Under normal eupnic breathing conditions, we evaluated inspiratory diaphragm motor activation by performing in vivo EMG recording from ipsilesional hemi-diaphragm. Representative EMG traces from ventral portion of hemi-diaphragm: medium only (**C**); bulk unsorted astrocytes (**D**); Type C astrocytes (**E**). Quantification of amplitude of inspiratory EMG bursting in ventral hemi-diaphragm (**B**). Medium: 0.039 ± 0.0093 µV.s.s; bulk: 0.067 ± 0.012; Type C: 0.068 ± 0.10; medium vs. bulk: p = 0.17; medium vs. Type C: p = 0.15; bulk vs. Type C: 0.99; one-way ANOVA.

## DISCUSSION

This innovative study is the first to therapeutically utilize the specialized function of a defined astrocyte subpopulation via a transplantation-based strategy, a novel approach for SCI repair that can potentially also extend to other neurological diseases. Furthermore, our findings show that Type C astrocyte transplantation was able to enhance reconnection of damaged respiratory neural circuitry that controls critically-important diaphragm function (Figure 6). Additionally, we tested this strategy in a model of chronic cervical SCI, which is critical given that individuals affected by SCI often suffer from long-term respiratory compromise and also because the vast majority of patients are chronically-injured.

**Figure 6:**
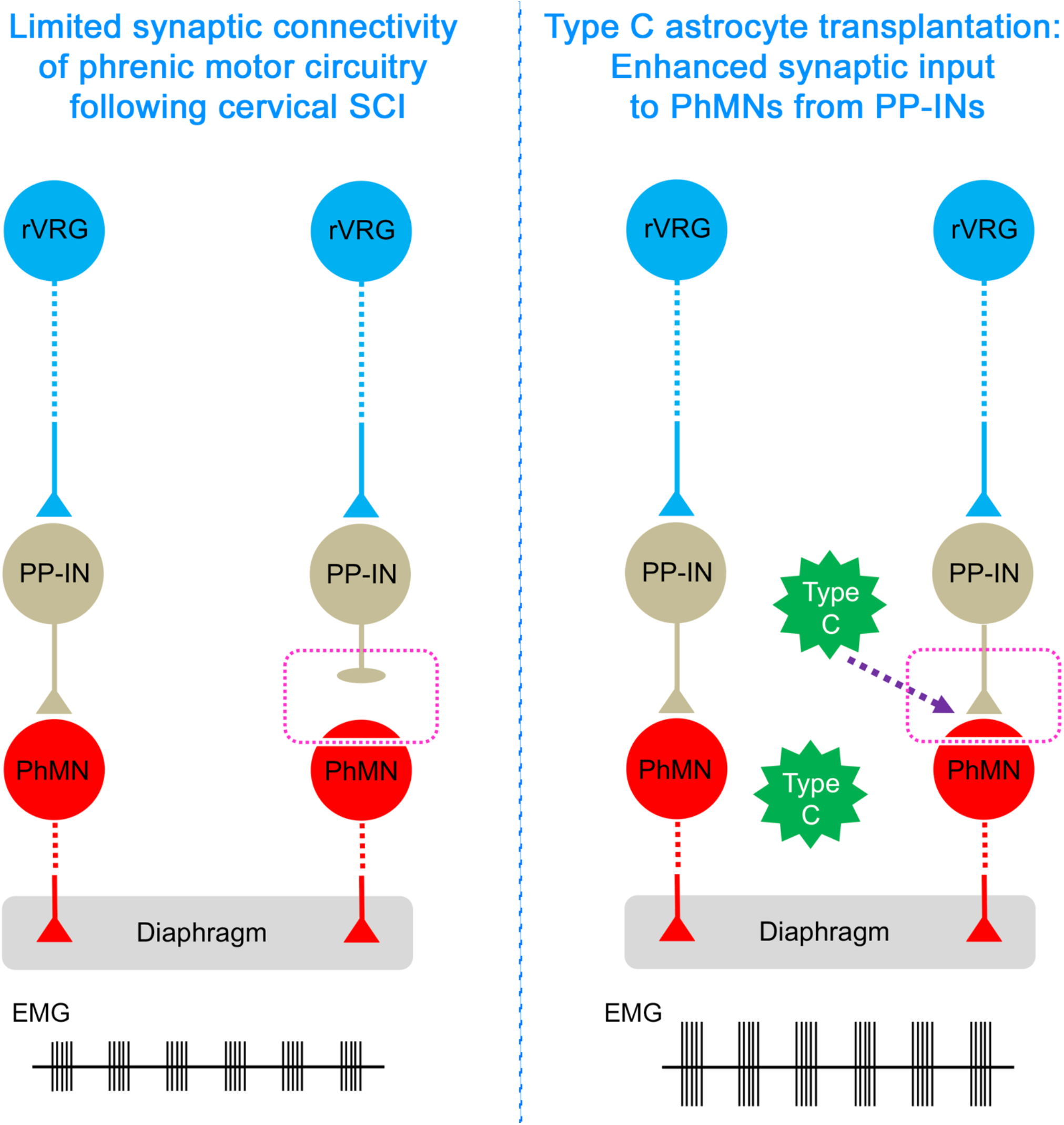
Model summarizing findings. (**A**) In C2HX rats administered PAP but not receiving Type C astrocyte transplantation (or receiving transplantation of other astrocyte subpopulations), there was limited synaptic reconnectivity between PP-IN and PhMNs, resulting in reduced recovery of inspiratory diaphragm motor activation. (**B**) In PAP-treated C2HX rats receiving transplantation of Type C astrocytes into the ipsilesional phrenic nucleus, there was significantly increased excitatory synaptic input onto PhMNs and enhanced synaptic reconnection of PP-IN/PhMN circuitry, allowing for greater drive to PhMNs.

We previously reported that Type C astrocytes are present in spinal cord at very low levels after cervical SCI ^11^. We performed C2Hx on *Aldh1l1^CreER/+^;Rosa26^tdTom^* mice and used flow cytometry to quantify distribution of Type A, B, C, D and E astrocyte subpopulations. In laminectomy-only uninjured animals and at both 14 and 35 days post-C2Hx, we found very low numbers of Type C astrocytes in cervical spinal cord, while the Type A astrocyte population was found at the highest percentage. We further examined distribution of Type A-E astrocyte subpopulations in intact and injured cervical spinal cord using HiPlex RNAscope in situ hybridization. Similar to our flow cytometry findings, we found with RNAscope analysis that synaptogenic Type C astrocytes are found at low levels (i.e., less than 5% of all Aldh1l1^+^ astrocytes in all experimental conditions): (1) in both intact and injured cervical spinal cord; (2) in both dorsal horn and ventral horn; and (3) in SCI animals at both lesion site and caudal intact locations. We also found that cervical SCI did not induce an increase in the percentage of Type C astrocytes compared to uninjured control at any location. Collectively, these previous results demonstrate that synaptogenic Type C astrocytes that could contribute to repair processes are not present in injured spinal cord, supporting the rationale for employing intraspinal Type C transplantation to promote synaptic connectivity.

Synaptic connections may be altered between multiple neuron populations in response to Type C astrocyte transplantation. Using PRV analysis, we focused on connectivity between PP-INs and PhMNs given the important role played by PP-INs in diaphragm function following cervical SCI ^51^. Nevertheless, Type C astrocyte transplantation may have increased synaptic input to PhMNs from other neurons besides PP-INs, including rVRG neurons in ipsilesional and contralesional medulla. As one example, descending serotonergic input plays a role in modulating PhMN excitability ^52^. To this point, we find that – after C2Hx – PAP increases 5-HT axon sprouting in the ipsilateral PhMN pool ^26^, suggesting that 5-HT synaptic innervation of PhMNs may be a substrate to target with Type C astrocytes for promoting recovery. To this point, it will be interesting moving forward to explore whether Type C astrocytes can impact formation of neurotransmitter synapse types beyond just glutamate.

Though we focused on phrenic motor circuitry, Type C astrocytes may have also affected connections between other neuronal populations in cervical spinal cord not involved in diaphragm function (e.g., motor circuitry controlling forelimb muscles; spinal reflex circuitry). In future work, we could assess effects of astrocyte subpopulation-specific transplantation on these additional circuits and functions following SCI. As systemically administered PAP and/or intraspinal Type C astrocyte transplantation may affect axon growth and synaptic connectivity of multiple neuron populations (i.e., both within phrenic circuitry and also in other non-respiratory spinal circuits), it is possible that one or both of these interventions may negatively impact certain behaviors. Aberrant structural plasticity is thought to in part play a role in development of maladaptive plasticity-mediated outcomes such as chronic neuropathic pain ^53^. While we did not assess these effects in the current study, this analysis could be performed in future work to determine effects on pain-related behavioral phenotypes such as non-evoked facial grimace ^54^, thermal hyperalgesia ^54–59^, and mechanical allodynia ^54,56–59^ in conjunction with evaluation of synaptic connectivity at relevant locations such as dorsal horn. Along these lines, we chose to test only a single paradigm for number of transplanted cells delivered per injection site, which was based on our previous experience with glial progenitor transplantation ^9,30,31,43^. If, for example, Type C astrocytes promote maladaptive plasticity by inducing too many synaptic connections in these circuits, transplanted cell numbers could be titered down to possibly achieve appropriate recovery without unwanted side effects.

While we found a strong trend in the effect of Type C astrocyte transplantation on diaphragm EMG/function, this result did not reach statistical significance. Though we verified that the C2Hx lesion was complete in every animal, there was still a degree of animal-to-animal variability in EMG results even within an experimental group, which is regularly observed across labs that use this SCI model to study diaphragm function. While we observed robust survival of transplant-derived cells in C3-C4 ventral horn, it is possible that our cell delivery paradigm was inadequate to spread transplanted cells at sufficient levels throughout the PhMN pool (including to target the more distal portions of their relatively-large dendritic trees) to induce a functional effect. Furthermore, it is also possible that increasing synaptic connectivity of phrenic circuitry alone is not sufficient to enhance functional recovery. However, our published findings in the C2Hx model show that the number of excitatory synapses on PhMN cell bodies after PAP delivery directly correlates with the degree of functional recovery ^42^, suggesting that a further increase in connectivity could enhance recovery. That being said, enhanced connectivity induced by Type C astrocytes may also need to be paired with additional effects such as changes to PhMN intrinsic excitability properties, alterations at the diaphragm neuromuscular junction, and others.

It will be important in future work to determine the mechanism(s) mediating the synaptogenic effects of transplanted Type C astrocytes in injured spinal cord. Studies have begun to identify astrocyte-derived factors that modulate synapse formation such as thrombospondin and glypicans (to name just a few) ^60^. In particular, the Deneen lab found that glypican 6 mediates in vivo synaptogenic effects of the CD51^+^ astrocyte subpopulation^10^. Moving forward, we can explore molecular mechanisms by which Type C astrocyte transplants impact synaptogenesis through manipulations that include knocking out or overexpressing candidate astrocyte-derived synaptomodulatory factors such as glypican 6 in transplanted cells, similar to our previous work targeting glutamate transporter expression in transplanted astrocyte progenitors in cervical SCI models ^30,31,43^.

While our study is the first to our knowledge to evaluate and compare the therapeutic effects of specific astrocyte subpopulations for SCI repair, previous work has begun to address this issue in models of neural injury. For example, intraspinal transplantation of fetal-derived glial progenitor cells that were pre-differentiated into astrocytes in vitro by exposure to bone morphogenetic protein-4 versus ciliary neurotrophic factor results in differential effects on axon growth and functional recovery ^61^. While these two populations of glial progenitor-derived astrocytes have not been identified as being physiologically relevant in vivo, this work does show that different types of astrocytes possess differential repair potential. In addition, previous work has shown differences in the effects of transplantation of immature versus mature astrocytes ^62,63^. Astrocytes derived from early neonatal cortex were grown in culture for either less than four days (immature) or for 28 days (mature) and then transplanted into a neonatal mouse model of callosal damage. The immature astrocytes showed beneficial effects on scar reduction and axon growth not observed with the mature astrocyte grafts. These studies illustrate how development age of astrocytes can impact differential therapeutic potential following transplantation. In the context of these previous investigations, our work is particularly interesting since we examined transplantation of defined astrocyte subpopulations that possess significant differences in the ability to promote synapse formation, a highly important astrocyte property that is physiologically-relevant both during nervous system development and in the adult.

Our findings support development of a toolkit of various astrocyte subpopulations that can be used for transplantation-based repair in a pathophysiological mechanism-tailored manner, just as different neuronal progenitor subtypes are used according to the specific disease (e.g., midbrain dopaminergic progenitors for Parkinson’s disease). While our study was specifically aimed at addressing debilitating respiratory circuit disruption after SCI, this work represents a first step (focused on just Type C astrocytes) toward the larger goal of determining whether astrocyte subpopulation-specific transplantation is a viable approach for nervous system repair. In future work, we can extend this approach to examining other astrocyte subpopulations, other SCI disease mechanisms, and even other nervous system diseases. Currently, our understanding of astrocyte diversity (i.e., development, gene/protein expression, function, etc.) is still early and evolving; nevertheless, our approach represents an exciting first step utilizing one defined population (Type C astrocyte) and targeting a specific disease mechanism (limited synaptic reconnectivity of damaged circuitry) for promoting respiratory recovery after SCI. Furthermore, it will be important to extend this approach to astrocyte progenitors. Although transplantation of postnatal CNS-derived differentiated astrocytes is likely not clinically translatable, we employed this paradigm to begin to explore the utility of these astrocyte subpopulations. Currently, differentiation of progenitors into specific astrocyte subpopulations is very limited. In future work, we can aim to differentiate glial progenitors (including those derived from sources such as induced pluripotent stem cells) into Type C astrocytes or other astrocytes subtypes.

## Acknowledgements

This work was supported by the National Institute of Neurological Disorders and Stroke (R01NS079702 and R01NS110385 to ACL). We thank the Center for Neuroanatomy with Neurotropic Viruses (CNNV) and the Princeton Neuroscience Institute Viral Core Facility for providing PRV.

## Ethics approval statement

All procedures were approved by the Thomas Jefferson University IACUC and conducted in compliance with the ARRIVE guidelines and NIH Guide for the Care and Use of Laboratory Animals.

## Patient consent statement

N/A

## Clinical trial registration

N/A

## Permission to reproduce material from other sources

N/A

## Statements relating to our ethics and integrity policies

This work adheres to Wiley’s “Best Practice Guidelines on Research Integrity and Publishing Ethics.”

## AUTHOR CONTRIBUTIONS (CRediT)

Conceptualization: AC Lepore

Data curation: P Michel-Flutot, AC Lepore

Formal analysis: P Michel-Flutot, A Harbeck, G Daszewska-Smith, AC Lepore

Funding acquisition: AC Lepore

Investigation: P Michel-Flutot, A Harbeck, S Suresh, G Daszewska-Smith, SJ Thomas, DA Jaffe, K Crowther, A Lauinger, MA Lyttle, S Li, AC Lepore

Methodology: P Michel-Flutot, A Harbeck, S Suresh, G Daszewska-Smith, AC Lepore

Project administration: AC Lepore

Resources: S Li, AC Lepore Software: N/A

Supervision: AC Lepore

Validation: P Michel-Flutot, AC Lepore

Visualization: P Michel-Flutot, A Harbeck, S Suresh, G Daszewska-Smith, A Lauinger, AC Lepore

Roles/Writing – original draft: P Michel-Flutot, AC Lepore

Writing – review & editing: P Michel-Flutot, AC Lepore

## ABBREVIATIONS

aldh1l1: aldehyde dehydrogenase 1 family member L1
CD51: integrin alpha-V
CD63: CD63 antigen
CD71: transferring receptor-1
CSA: cyclosporine A
CTB: cholera toxin B subunit
C2Hx: C2 hemisection
C2, C3, C4, C5, C6: cervical spinal cord level 2, 3, 4, 5, 6
DMSO: dimethyl sulfoxide
EMG: electromyography
FACS: fluorescence-activated cell sorting
GFAP: glial fibrillary acidic protein
GFP: green fluorescent protein
PAP: PTEN antagonist peptide
PhMN: phrenic motor neuron
PP-IN: pre-phrenic interneuron
PRV: pseudorabies virus
PTEN: phosphatase and tensin homolog
rVRG: rostral ventral respiratory group
SSC-A: side scatter a
SCI: spinal cord injury
VGluT2: vesicular glutamate transporter 2

